# A framework for the development of serum-free media for bovine dedifferentiated fat cells in cultivated meat

**DOI:** 10.64898/2026.12.28.777175

**Authors:** Bomi Park, Taehwan Lim, Ruben Torres-Sanchez, Yiling Zong, Andrew J. Stout, Natalie R. Rubio, John S. K. Yuen, David L. Kaplan

## Abstract

Bovine dedifferentiated fat cells (bDFATs) are a promising cell source for cultivated fat production, yet cost-effective, serum-free media (SFM) tailored to these cells have not been explored. Here, we present an integrated medium development strategy for bDFATs by combining design of experiments (DoE), transcriptomic profiling, multi-passage culture, and Bayesian optimization. Initial DoE and transcriptomic analysis guided the selection of growth factors and culture plate surface coatings, followed by medium refinement through multi-passage experiments and multi-objective Bayesian optimization balancing cell proliferation and supplementation cost. Two resulting SFM formulations reduced supplementation cost by 67.4% and 27.9% relative to the control SFM. Over five consecutive passages, the former formulation supported continued proliferation without insulin supplementation but resulted in lower cumulative population doublings than the control medium, whereas the latter formulation supported comparable cell expansion. These findings demonstrate the utility of integrating biological insights, experimental screening, and machine learning-based optimization into a systematic framework for SFM development that addresses both cell-specific requirements and economic considerations for cultivated fat production. This framework can be broadly applicable to other cell types in cultivated meat production where high proliferation and low medium costs are required.

## 1. Introduction

Cultivated meat is produced by expanding animal cells, which may then be differentiated into skeletal muscle and adipose tissue. Intramuscular fat (marbling) is a key component of meat quality, contributing to juiciness and mouthfeel, while its fatty acid composition shapes the flavor (Hausman et al., 2014; Fish et al., 2020). Incorporating adipose tissue into cultivated meat could therefore help reproduce the texture and flavor of conventional meat (Lew et al., 2024). Beyond mimicking conventional meat, cultivated fat can also be modified to improve texture, flavor, and nutritional quality (Yuen Jr et al., 2023; Sugama et al., 2025; Riquelme-Guzmán et al., 2026).

Commonly studied cell sources for cultivated fat include stromal vascular fraction (SVF)-derived cells (e.g., adipose-derived stem cells and preadipocytes), muscle-derived fibro-adipogenic progenitors (FAPs), and dedifferentiated fat cells (DFATs) (Yuen Jr et al., 2022). DFATs are proliferative, fibroblast-like populations obtained from mature adipocytes via buoyancy-based ceiling culture (Matsumoto et al., 2008). Compared with SVF-derived cells, DFATs constitute a relatively homogeneous cell population and retain their adipogenic capacity after prolonged expansion (Matsumoto et al., 2008). In addition, DFATs can be isolated from adipose tissue without cell sorting or surface markers, simplifying isolation compared with that of muscle-derived FAPs (Dohmen et al., 2022; Messmer et al., 2023). Despite these advantages, cultivated fat studies using DFATs have largely focused on porcine cells (Yuen Jr et al., 2022; Sugii et al., 2023), whereas research on bovine DFATs (bDFATs) has been mostly limited to studying adipogenesis and lipid metabolism (Wei et al., 2013; Oki et al., 2022) and antioxidant responses to heat stress (Kra et al., 2021) in serum-containing media.

One of the major challenges in cultivated meat research and manufacturing is the culture medium, particularly expensive components such as fetal bovine serum (FBS) and recombinant growth factors. FBS has been traditionally used to supply nutrients, proteins, and growth factors required for cell culture, but it is expensive, prone to batch variability, undefined in composition, and incompatible with the ethical goals and commercial scalability of cultivated meat (Post et al., 2020). Thus, developing cost-effective serum-free medium (SFM) is essential for the commercial-scale production of cultivated meat production. Recent research has made significant strides in replacing serum with alternatives such as plant protein isolates and microbial lysates (Stout et al., 2023; Lim et al., 2024; Dolgin et al., 2025).

Once serum is replaced, recombinant growth factors remain a major cost driver in SFM. Several strategies have been explored to reduce growth factor costs, including developing thermostable variants (Dvorak et al., 2018), engineering cells for autocrine growth factor production (Stout et al., 2024), and supplementing media with unpurified lysates of microbes expressing growth factors (Dolgin et al., 2026). In addition, exogenous supplementation can be optimized by removing non-essential growth factors and lowering essential ones to their minimum effective levels. Minimizing exogenous growth factor inputs may also benefit downstream processing, such as washing during harvest, and limit residual levels in the final product, as these residues may pose food safety concerns (Ong et al., 2021).

To develop a cost-effective SFM, various methods can be employed, including literature-guided, one-factor-at-a-time (OFAT) screening followed by long-term validation (Kolkmann et al., 2022; Stout et al., 2022; Lim et al., 2024), transcriptomic profiling (RNA-seq) (Messmer et al., 2022, 2023), design of experiments (DoE) (Amirvaresi & Ovissipour, 2025), and machine learning-based approaches (e.g., Bayesian optimization) (Cosenza et al., 2022). These methods can be combined because each covers a different stage in media development. For example, OFAT screening and multi-passage culture establish baseline performance, RNA-seq narrows candidate growth factor targets, and DoE and Bayesian optimization efficiently explore multi-component formulations. Here, we present an integrated framework combining these methods to develop a reduced-cost SFM for bDFAT expansion.

## 2. Materials and methods

### 2.1. Cell isolation and culture maintenance

Primary bDFATs were isolated from tailhead adipose tissue obtained from a two-year-old castrated male Angus-Holstein crossbred bovine. Briefly, ∼5 g of fat tissue was excised under an approved animal protocol (Tufts University-Tufts Medical Center IACUC, protocol #G2023-65). Fat tissue was separated from connective tissue and fascia (if present) using tweezers and a scalpel and digested in 0.2% (w/v) collagenase Ⅱ (Worthington Biochemical #LS004176, Lakewood, NJ, USA) at 37°C and 200 rpm (19 mm orbit) for 90 min in an orbital shaking incubator.

The digested tissue was filtered through 750 µm and then 300 µm cell strainers and centrifuged at 400 g for 5 min. The buoyant mature adipocyte fraction was collected, washed through a second centrifugation at the same settings, and then pre-plated for 2 days to induce the adhesion-based sequestration of undesired cells (e.g., fibroblasts) onto the surface of T12.5 tissue culture flasks coated with recombinant laminin-511 E8 fragments (laminin-511, 0.5 µg/cm², Iwai North America #N892021, San Carlos, CA, USA) in media containing Advanced DMEM/F-12 (Thermo Fisher Scientific #12634028, Waltham, MA, USA) with 10% (v/v) FBS (Thermo Fisher Scientific #A5670402), 5 ng/mL fibroblast growth factor 2 (FGF-2, PeproTech #100-18B, Cranbury, NJ, USA), and 100 µg/mL Primocin (InvivoGen #ant-pm-05, San Diego, CA, USA). The non-adhered, buoyant lipid-fraction was then transferred to a separate laminin-511-coated T12.5 flask completely filled with media (∼36 mL) to exclude air, inverted, and then ceiling-cultured at 37°C. After 2 days, any remaining, contaminating, non-lipid-laden cells were physically removed by scraping with a gel-loading tip followed by three rinses with DPBS (Thermo Fisher Scientific #14190144), and ceiling culture was continued in fresh medium for 3 days. Flasks were re-inverted, and cells were passaged once they reached 80-100% confluence. For maintenance, cells were rinsed with DPBS, detached with TrypLE (Thermo Fisher Scientific #12604021), neutralized with an equal volume of trypsin inhibitor (Thermo Fisher Scientific #17075029), centrifuged at 300 g for 5 min, and seeded at 6,000-10,000 cells/cm^2^. Medium was exchanged every 2-3 days.

An immortalized population of the above-described bDFATs was also used in this study; these immortalized bDFATs (ibDFATs) were cultured in the latest SFM formulation developed by the time of culture or the same SFM supplemented with 2.5% FBS. All other culture conditions and passaging procedures were the same as those used for bDFATs.

### 2.2. Fractional factorial screening

A two-level, five-factor (2^5-1^) fractional factorial design (16 conditions, n = 2 each) was generated using JMP Pro 17 (JMP Statistical Discovery LLC, Cary, NC, USA). The basal medium consisted of Advanced DMEM/F-12 supplemented with AlbuMAX (Thermo Fisher Scientific #11021011) to a final albumin concentration of 2.4 mg/mL, 1X GlutaMAX (Thermo Fisher Scientific #35050061), 15 ng/mL FGF-2, and 100 µg/mL Primocin. A growth factor cocktail containing 10 ng/mL each of platelet-derived growth factor BB (PDGF-BB, Qkine Ltd #Qk044, Cambridge, UK), leukemia inhibitory factor (LIF, Qkine Ltd #Qk036), vascular endothelial growth factor (VEGF, Qkine Ltd #Qk048), and hepatocyte growth factor (HGF, Qkine Ltd #Qk060) was tested as a single factor and was either included or omitted.

Hydrocortisone (Sigma-Aldrich #H0888, St. Louis, MO, USA) was tested at 0.1 and 25 µM. Three cell attachment substrates, including VTN-N (1.5 µg/cm^2^), laminin-511 (0.5 µg/cm^2^), and Peptite-2000 (P2000, 10 µg/mL, Advanced BioMatrix #5020, Carlsbad, CA, USA), were also tested as present or absent. Basal medium with 10% FBS and Beefy-9 medium (Stout et al., 2022) were used as controls.

bDFATs were seeded at 10,000 cells/cm^2^ in a 96-well plate and cultured for 3 days. Wells were imaged using an Invitrogen EVOS M7000 Imaging System (Life Technologies, Bothell, WA, USA). Confluence (% area occupied by cells) was quantified using ilastik (Berg et al., 2019) and CellProfiler (Carpenter et al., 2006) and normalized to the 10% FBS control.

### 2.3. RNA extraction, library preparation, and sequencing

bDFATs at passage 4 (P4) were cultured in SFM1 (Fig. 1C) containing 1.5 µg/cm² VTN-N at a density of 6,000 cells/cm². Upon reaching 70-85% confluence, cells were dissociated using TrypLE and passaged into P5 at a seeding density of 17,000 cells/cm² using SFM1 containing 1.5 µg/cm^2^ VTN-N. P5 cells were harvested for RNA extraction upon reaching 70-85% confluence, as estimated visually. Following detachment with TrypLE, cells (n=3) were pelleted by centrifugation and shipped to Novogene Corporation Inc. (Sacramento, CA, USA) on dry ice for sample processing and RNA sequencing. Briefly, following RNA extraction and quality control, mRNA was purified from total RNA using poly-T oligo-attached magnetic beads. cDNA was synthesized, followed by end repair, A-tailing, adapter ligation, size selection, amplification, and purification to generate sequencing libraries. Libraries were sequenced on an Illumina NovaSeq X Plus platform (Illumina, San Diego, CA, USA) using paired-end 150 bp reads. The sequencing generated approximately 6.4-7.8 Gb of clean data per sample, with a Q30 score ≥ 96.8% (Q20 ≥ 98.2%). Raw sequencing reads were processed by Novogene, including filtering of low-quality reads and trimming of sequencing adapters. The processed reads were aligned to the bovine reference genome ARS-UCD2.0 (RefSeq assembly accession: GCF_002263795.3) using HISAT2 (v2.0.5). Gene expression levels were quantified using FeatureCounts (v1.5.0-p3) and provided as Fragments Per Kilobase of transcript per Million mapped reads (FPKM).

**Fig. 1.**
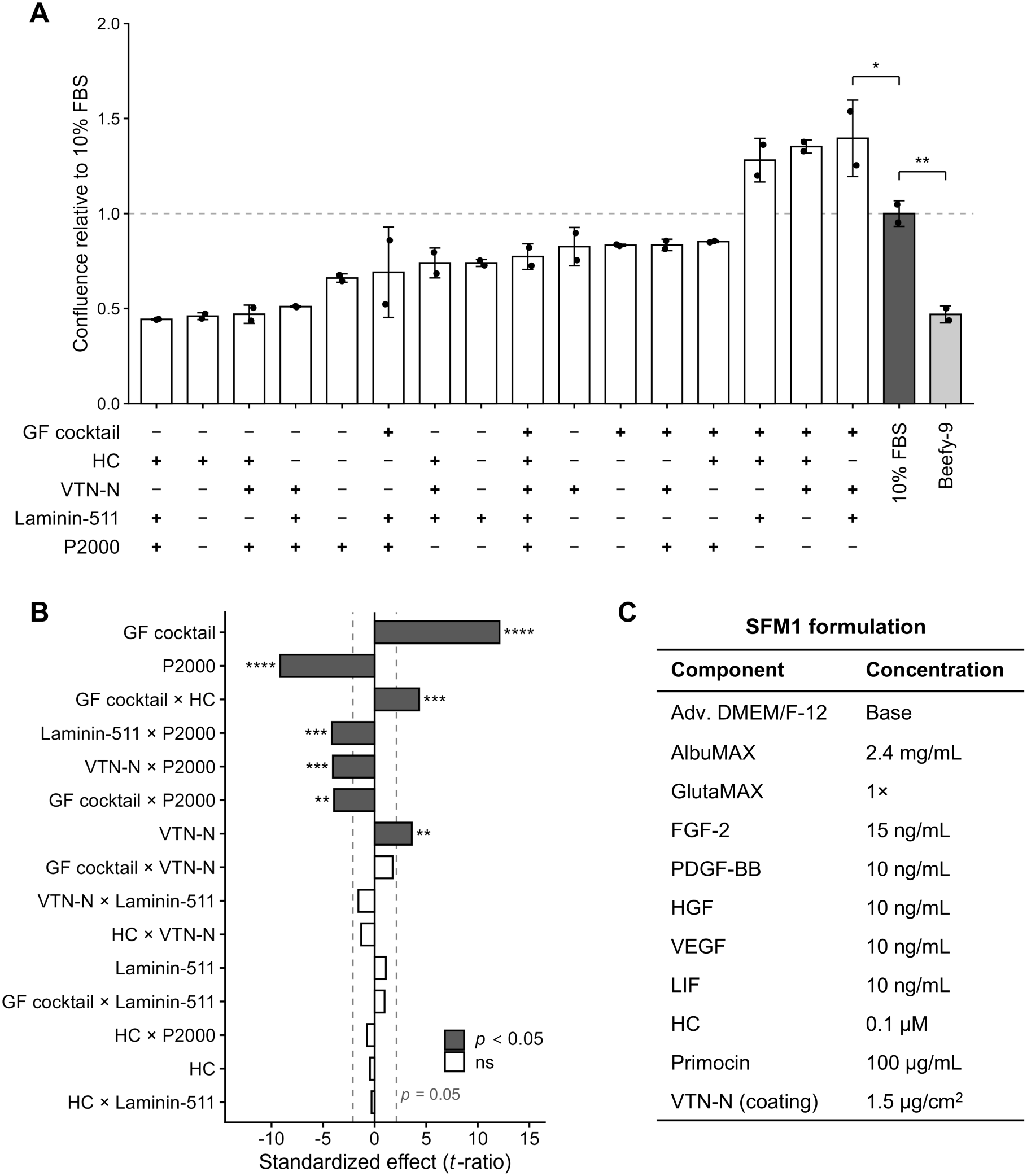
Fractional factorial screening for an initial serum-free medium (SFM1) for bovine dedifferentiated fat cells (bDFATs). (A) Relative confluence of bDFATs (seeded at 10,000 cells/cm^2^) cultured for 3 days across the 16 serum-free conditions of the 2^5-1^ screen, normalized to the 10% FBS control (dashed line), with Beefy-9 (Stout et al., 2022) as an additional control. Advanced (Adv.) DMEM/F-12 supplemented with AlbuMAX, GlutaMAX, FGF-2, and Primocin was used as the basal medium (see concentrations in Fig. 1C). (+) and (-) indicate the presence or absence of the growth factor (GF) cocktail (10 ng/mL each of PDGF-BB, LIF, VEGF, and HGF) and surface coatings (1.5 µg/cm^2^ vitronectin [VTN-N], 0.5 µg/cm^2^ laminin-511, and 10 µg/mL Peptite-2000 [P2000]), or high (25 µM) versus low (0.1 µM) hydrocortisone (HC). Data are presented as mean ± SD with individual replicates (n = 2). Statistical analysis was performed by one-way ANOVA with Tukey’s HSD test, with comparisons shown between the two controls and between 10% FBS and the highest serum-free condition (\**p* < 0.05 and \*\**p* < 0.01). (B) Standardized effects (*t*-ratios) of main effects and two-factor interactions on the short-term growth of bDFATs. Dashed vertical lines indicate *p* = 0.05, and filled bars show significant terms (\*\**p* < 0.01, \*\*\**p* < 0.001, and \*\*\*\**p* < 0.0001; ns, not significant). (C) SFM1 formulation based on the screening results.

### 2.4. Bioinformatic analysis

Gene expression profiles were analyzed in R (v4.6.2) to identify candidate growth factors and extracellular matrix (ECM) coatings for serum-free bDFAT expansion. Curated human ligand-receptor interactions from CellChatDB (Jin et al., 2021) were retrieved using OmnipathR (v4.2.0) (Türei et al., 2021). Heteromeric complexes were decomposed into their constituent subunits, and human gene symbols were mapped to *Bos taurus* (NCBI TaxID: 9913) orthologs using babelgene (v22.9). The mapped dataset was queried for non-integrin receptors associated with eight ligand genes corresponding to six SFM1 components (PDGF-BB, FGF-2, HGF, VEGF, LIF, and basal-medium insulin) and two candidate supplements (epidermal growth factor [EGF] and insulin-like growth factor 1 [IGF-1]). For the ECM analysis, interactions involving vitronectin, fibronectin, laminins, or collagens were retrieved, and the constituent subunits of the integrin receptors annotated for each ECM class were extracted. FPKM values for these ligands, receptors, and integrin subunits were obtained from the RNA-seq dataset. For laminins and collagens, only the four most highly expressed genes in each class were shown.

### 2.5. Multi-passage culture

Growth factor screening was based on SFM2, which consisted of DMEM/F-12 (Thermo Fisher Scientific #11330032) supplemented with canola meal isolate (cAlbumin, Deco Labs, Inc. #CALB-L01-1G, Boston, MA, USA), insulin (Thermo Fisher Scientific #12585014), transferrin (InVitria #777TRF029, Junction City, KS, USA), selenium (Sigma-Aldrich #S5261), ethanolamine (Sigma-Aldrich #E0135), glutathione (Thermo Fisher Scientific #J62166-06), ascorbic acid 2-phosphate (Sigma-Aldrich #49752), FGF-2, PDGF-BB, EGF (PeproTech #AF-100-15), and Primocin (full composition in Fig. 3A). bDFATs harvested from maintenance cultures were resuspended in growth factor-free SFM2 (omitting FGF-2, PDGF-BB, and EGF). At least 15 min before seeding, wells of a coverslip-bottom 96-well plate were precoated with 1.5 µg/cm^2^ VTN-N, with a total coating volume of 43.5 µL per well. Cells were then seeded at 8,000 cells/cm^2^ in a final volume of 86 µL of SFM2 containing 0.4 mg/mL cAlbumin and different levels of growth factors. Wells were imaged after cell attachment to measure baseline confluence as described in Section 2.2 and again 2-3 days after seeding, immediately before passaging. For passaging, cells were washed with 200 µL of DPBS and detached with 100 µL of TrypLE at 37 °C for 10 min. After confirming cell detachment, an equal volume of trypsin inhibitor was added, and cell suspension was transferred to the corresponding well of a V-bottom 96-well plate and centrifuged at 350 g for 5 min. Each pellet was resuspended in the corresponding medium. The resuspension volume was calculated from the pre-passage confluence of each well to target an initial confluence of approximately 20%. The resuspended cells were transferred to a coverslip-bottom 96-well plate containing 1.5 µg/cm^2^ of VTN-N. Wells were then imaged after 1 h of incubation and again at the next passage.

cAlbumin concentration screening was conducted using bDFATs resuspended in SFM2 without cAlbumin and seeded at 12,000 cells/cm^2^ in a coverslip-bottom 96-well plate containing 1.5 µg/cm^2^ of VTN-N. The initial medium volume was 62.5 µL per well. After 1 h for cell attachment, an equal volume of SFM2 containing various cAlbumin concentrations was added. Wells were then imaged to determine baseline confluence. Three days after seeding, wells were imaged immediately before passaging. The second passage was conducted using the same method described above for growth factor screening. For both experiments, the number of doublings in confluence was calculated as log_2_ (final confluence/post-attachment confluence).

### 2.6. Bayesian optimization

#### Experimental design and Bayesian optimization of serum-free medium

To generate the initial training dataset (iteration 0) for Bayesian optimization, a DoE approach was used. A 2^3^ full factorial design (8 conditions, n = 6 each) was generated using JMP software (v19.1.3) by varying concentrations of bPDGF-BB (Qkine Ltd #Qk079-FG), bFGF2-G3 (Qkine Ltd #Qk081-FG), and insulin, the three main cost drivers in SFM2.5. The ibDFAT cell line, established during earlier medium development, was used throughout all Bayesian optimization iterations and the following study.

All medium formulations generated during the initial DoE and subsequent Bayesian optimization iterations were experimentally evaluated using the same cell culture and count procedures. Briefly, ibDFATs were seeded at a density of 7,200 cells/cm^2^ in a 96-well plate with 200 µL of the corresponding medium formulation per well and cultured for 4 days. One hundred µL of medium was removed, and 100 μL of 4% paraformaldehyde (Thermo Fisher Scientific #J61899.AP) was added to the remaining 100 μL of medium for fixation. Nuclei were stained with Hoechst 33342 (5 μg/mL, Biotium #40046, Fremont, CA, USA) for 15 min and imaged immediately using a Celigo imaging cytometer (Revvity, Waltham, MA, USA). The number of stained nuclei (cell count) served as the cell proliferation response. For the cost response, the unit cost of each supplement was calculated by dividing price by weight (Table S1), and the combined supplementation cost of each formulation was calculated as:

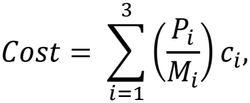

where *P_i_* is the purchase price of each supplement (*i*) in US dollars (USD), *M_i_* is the purchased mass, and *c_i_* is the added mass per medium. The resulting cost was expressed in $/L. The basal medium and all other ingredients were excluded from the calculation.

Gaussian process (GP) models with a Matérn 5/2 correlation function were fitted to model the responses as a function of bPDGF-BB, bFGF2-G3, and insulin concentrations. Two optimization objectives, including maximizing cell proliferation and minimizing the combined cost of bPDGF-BB, bFGF2-G3, and insulin supplementation, were given equal weight in the desirability (*D*(*x*)) calculation:

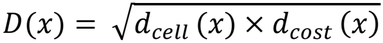

where *x* represents the medium composition, *d_cell_*(*x*) and *d_cost_*(*x*) are the individual desirability values calculated from the model-predicted cell proliferation and supplementation cost, respectively.

Following the initial experimental design, nine sequential Bayesian optimization iterations were performed, with the GP models updated after each iteration by incorporating newly acquired experimental data. Subsequent formulations were selected using a combination of the JMP criteria “Max Expected Improvement,” “Max Desirability Std Dev,” and “Max Multimodel Std Dev,” incorporating predicted improvement and uncertainty into experimental selection. Previously evaluated formulations were also selected for repeat evaluation using the “Replicate Best Training Run” criterion in iterations 6, 8, and 9. The final dataset comprised 54 experimental records, including repeat evaluations of selected formulations. Based on the final GP models, the optimized formulations were identified by maximizing the overall desirability function for each optimization objective.

#### Analysis and visualization of optimization outcomes

Experimental data and model predictions were exported from JMP and processed in R (v4.6.0) using the readxl (v1.5.0), dplyr (v1.2.1), and tidyr (v1.3.2) packages. Figures were generated using ggplot2 (v4.0.3), viridis (v0.6.5), ggtext (v0.1.2), scales (v1.4.0), and patchwork (v1.3.2). Optimization progress was visualized by plotting the overall desirability of each formulation and the cumulative maximum across iterations. The trade-off between cell count and supplementation cost was assessed using the observed Pareto front. Prediction profiles and two-dimensional contour plots were generated by varying one or two factors, respectively, while holding the remaining factors at the concentrations of each selected formulation.

#### Multi-passage cultures for validation of Bayesian-optimized SFM

To evaluate the ability of optimized SFM formulations to sustain cell proliferation over extended culture periods, ibDFATs were serially passaged under the respective medium conditions. Cells were seeded in a 12-well plate at a density of 5,000-6,000 cells/cm^2^. Prior to cell seeding, the plates were coated with VTN-N (1.5 μg/cm^2^) for 15-30 min. Upon reaching ∼80% confluence, cells were detached using TrypLE, centrifuged at 300 g for 5 min, resuspended in the respective media, counted using a Countess 3 FL Automated Cell Counter (Invitrogen, Carlsbad, CA, USA), and reseeded into a new 12-well plate. This process was repeated throughout the long-term culture period. Doubling time was calculated by dividing the culture duration (h) by the base-2 logarithm of the ratio of harvested to seeded cell numbers. Population doublings for each passage were calculated by dividing the culture duration by the doubling time, and cumulative population doublings were obtained by summing the population doublings across successive passages.

## 3. Results and discussion

### 3.1. Initial screening of SFM components and surface coatings

Several SFM have been developed for bovine muscle and adipose progenitor cells (Kolkmann et al., 2022; Mitić et al., 2023; Skrivergaard et al., 2023; Stout et al., 2022). We selected Advanced DMEM/F-12 as the basal medium for bDFAT culture because it contains AlbuMAX (lipid-rich albumin), insulin, transferrin, and selenium, which are commonly used in these formulations. With additional AlbuMAX and FGF-2, this medium was used in a short-term, confluence-based screen evaluating a growth factor cocktail, hydrocortisone concentrations, and surface coatings to identify an initial serum-free formulation for further optimization (Fig. 1A).

Beefy-9 (Stout et al., 2022), developed for bovine satellite cells, resulted in lower confluence than the 10% FBS control and most of the tested serum-free conditions. This result suggests that a medium developed for one cell type is not necessarily suitable for another cell type isolated from the same species. Even cells isolated from the same tissue can have distinct transcriptomic profiles, including differences in receptor expression, likely resulting in different medium requirements for proliferation (Dohmen et al., 2022). In this work, the top three conditions with mean confluence higher than 10% FBS, all contained the growth factor cocktail and used laminin-511, VTN-N, or their combination (Fig. 1A). Standardized effect analysis (*t*-ratios, each effect estimate divided by its standard error) showed positive main effects for the growth factor cocktail and VTN-N and a negative main effect for P2000, whereas laminin-511 and hydrocortisone main effects were not significant (Fig. 1B). These findings suggest that bDFATs benefit from one or more growth factors in the cocktail, favor VTN-N over laminin-511 and the synthetic coating P2000, and do not require high hydrocortisone concentrations. Based on these findings, we included the growth factor cocktail, VTN-N, and 0.1 µM hydrocortisone in the initial serum-free formulation, designated SFM1, for subsequent optimization (Fig. 1C).

### 3.2. Transcriptomic profiling to determine growth factor supplementation and ECM coating

#### Growth factor receptors

Transcriptomic profiling of growth factors and their receptors has been used to prioritize candidates for supplementation experiments (Gross et al., 2022; Messmer et al., 2022, 2023; Daneshpour et al., 2023). We therefore performed bulk RNA-seq on bDFATs cultured in SFM1 to select candidate growth factors for serum-free expansion (Fig. 2A).

**Fig. 2.**
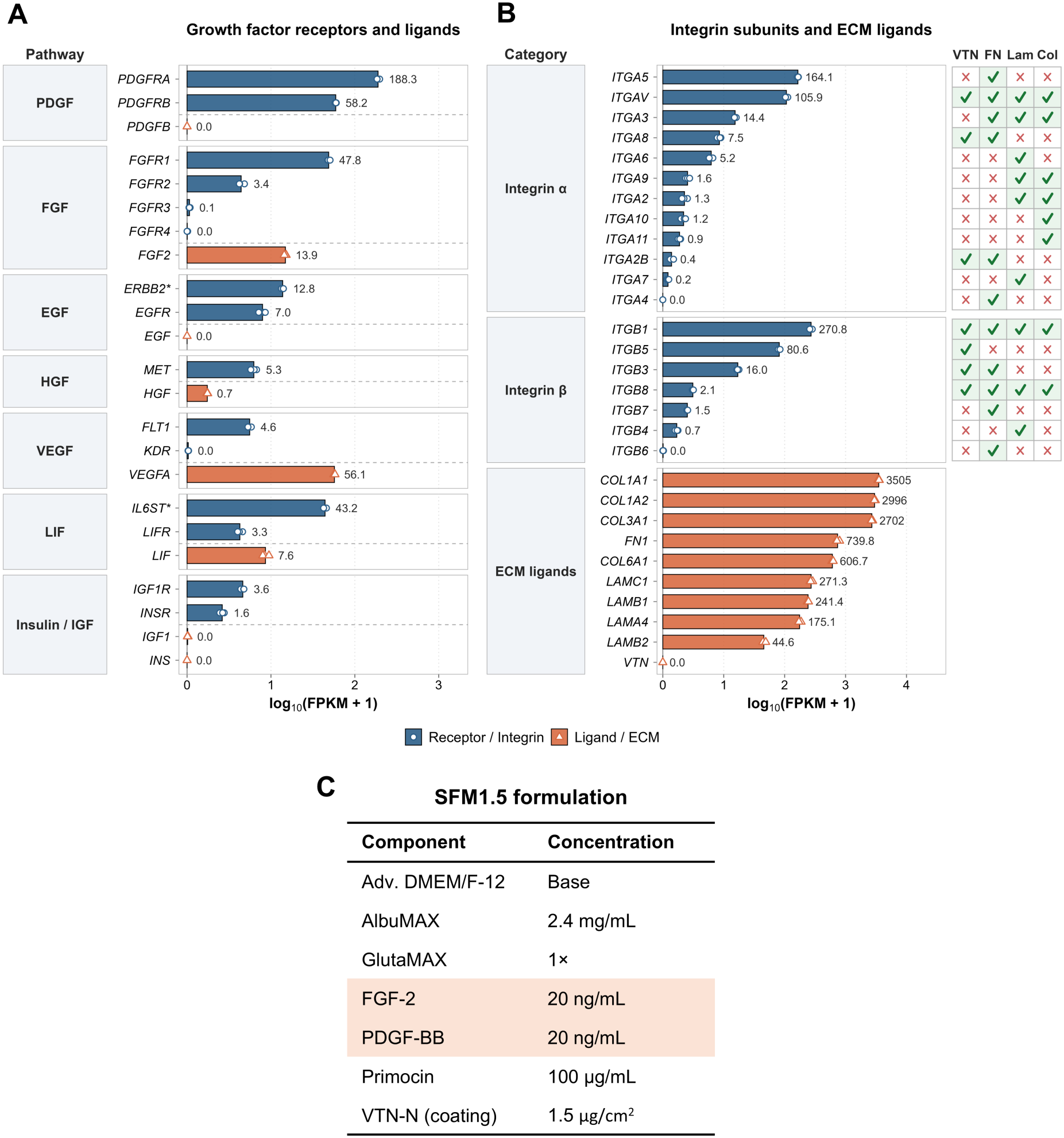
Transcriptomic profiling of growth factor signaling and cell adhesion-related genes in bovine dedifferentiated fat cells (bDFATs) cultured in serum-free medium (SFM1, Fig. 1C). (A) Growth factor receptors-ligands and (B) integrin subunits-extracellular matrix (ECM) ligand interactions were extracted from *Bos taurus*-mapped CellChatDB (Jin et al., 2021). Bars show mean log_10_ (FPKM + 1) (n = 3) with individual replicate values (blue circles, receptors or integrin subunits; orange triangles, ligands or ECM) and mean FPKM values. Asterisks (*) within the growth factor receptors indicate shared signaling co-receptors. The matrix next to integrin subunits shows interactions with vitronectin (VTN), fibronectin (FN), laminins (Lam), and collagens (Col) retrieved from CellChatDB (green check, binding; red cross, not listed). (C) SFM1.5 formulations based on the RNA-seq results. Shaded rows indicate modifications from SFM1; HGF, VEGF, LIF, and HC were omitted.

Among the receptors examined, *PDGFRA* and *PDGFRB* were the most highly expressed, which is consistent with prior literature showing that PDGFR signaling promotes the proliferation of adipogenic progenitors (Rivera-Gonzalez et al., 2016; Sun et al., 2024). In contrast, endogenous *PDGFB* was undetectable. PDGFRα and PDGFRβ are cell-surface receptors that form three dimeric combinations (αα, αβ, and ββ) upon ligand binding; PDGF-BB binds and activates all three receptor dimers, whereas PDGF-AA activates only the PDGFR-αα homodimer (Chen et al., 2013). Given the high expression of both *PDGFRA* and *PDGFRB* and undetectable *PDGFB*, exogenous PDGF-BB likely supports bDFAT growth by activating PDGFR signaling.

*FGFR1*, the predominant FGF receptor expressed, was the third most highly expressed growth factor receptor in bDFATs (Fig. 2A). Its role in adipose progenitor proliferation and self-renewal is well established (Zaragosi et al., 2006; Widberg et al., 2009). Endogenous *FGF2* was also detected across all three replicates, consistent with autocrine FGF-2 signaling reported in adipose progenitors (Zaragosi et al., 2006). Because these cells were profiled in FGF-2-supplemented SFM1 and RNA-seq does not measure secreted protein levels, these data alone cannot determine whether endogenous FGF-2 is sufficient for serum-free proliferation without exogenous supply. Given the high *FGFR1* expression, we kept FGF-2 supplementation and tested whether its concentration could be optimized in subsequent experiments.

For the remaining growth factors in SFM1, receptor expression was negligible or modest compared with *PDGFRA*, *PDGFRB*, and *FGFR1*: *MET* for HGF; *KDR* and *FLT1* for VEGF; and *LIFR* for LIF (Fig. 2A). Although *IL6ST* was highly expressed, it is not specific to LIF and is shared across the IL-6 cytokine family. Moreover, endogenous *VEGFA* and *LIF* were already expressed, and HGF primarily supports bovine satellite cells rather than adipogenic progenitor cells (Messmer et al., 2023). In the insulin/IGF pathway, *IGF1R* and *INSR* also showed relatively low expression. In contrast, *ERBB2* and *EGFR* showed higher expression in all three replicates, while endogenous *EGF* was undetectable. Because EGF had not been included in SFM1, we decided to test it during growth factor screening. Based on these results, we omitted VEGF, LIF, and HGF and chose not to supplement IGF-1 to reduce medium complexity and cost, while increasing PDGF-BB and FGF-2 to 20 ng/mL each to ensure sufficient signaling prior to dose optimization. We also omitted hydrocortisone to simplify the medium further.

#### Integrin subunits

We also examined integrin subunit and endogenous ECM ligand expression to evaluate ECM coating requirements for serum-free bDFAT culture (Fig. 2B). *ITGB1* and *ITGAV*, which are shared across multiple integrins and associated with all four ECM classes, were expressed at high levels. *ITGA5* (fibronectin), *ITGB5* (vitronectin), and *ITGB3* (vitronectin and fibronectin) were also highly expressed. In contrast, subunits specific to laminin (*ITGA6*, *ITGA7*, and *ITGB4*) or collagen (*ITGA10* and *ITGA11*) were expressed at lower levels.

Endogenous ECM ligand expression showed a clear difference between the four ECM classes. bDFATs expressed abundant collagen (*COL1A1*, *COL1A2*, *COL3A1*, and *COL6A1*), fibronectin (*FN1*), and laminin (*LAMC1*, *LAMB1*, *LAMA4*, and *LAMB2*), but no detectable *VTN*. Given that adipogenic progenitors actively remodel their ECM during culture (Uetaki et al., 2022), gene expression at a single time point may not fully reflect ECM requirements throughout culture. However, vitronectin plays a major role in cell attachment in FBS (Hayman et al., 1985). The absence of endogenous vitronectin transcripts relative to the other ECM genes, together with the high expression of vitronectin-binding integrin subunits in bDFATs, suggested keeping VTN-N as the surface coating for serum-free expansion. Based on the RNA-seq results, we formulated SFM1.5 and evaluated this medium with VTN-N coating during multi-passage expansion (Fig. 2C).

### 3.3. Multi-passage culture to refine SFM formulation

It is important to validate cell growth in multi-passage culture when developing SFM. Short-term, single-passage culture can be confounded by carryover effects from prior serum-containing culture. Although multi-passage culture is impractical for complex design of screening with many medium components via DoE, it becomes feasible for targeted comparisons or OFAT optimization once candidate components have been narrowed down.

Accordingly, we performed longer-term cultures of bDFATs in SFM1.5. Although SFM1.5 supported bDFAT growth over multiple passages, cells gradually showed morphological changes, developing opaque, lipid-like accumulations (Fig. S1). Similar accumulations were previously observed in bovine satellite cells adapted to albumin-containing Beefy-9 (Stout et al., 2022), which might be attributed to albumin. We therefore replaced AlbuMAX (bovine serum albumin containing free fatty acids and cholesterol) with cAlbumin to resolve this issue while removing animal-derived components. Because Advanced DMEM/F-12 itself contains 0.4 mg/mL AlbuMAX, we replaced it with basal DMEM/F-12 supplemented with 0.4 mg/mL cAlbumin (Stout et al., 2023) and EGF along with key non-albumin supplements present in Advanced DMEM/F-12, including insulin, transferrin, sodium selenite, ethanolamine, glutathione, and ascorbic acid 2-phosphate, to formulate SFM2 (Fig. 3A).

**Fig. 3.**
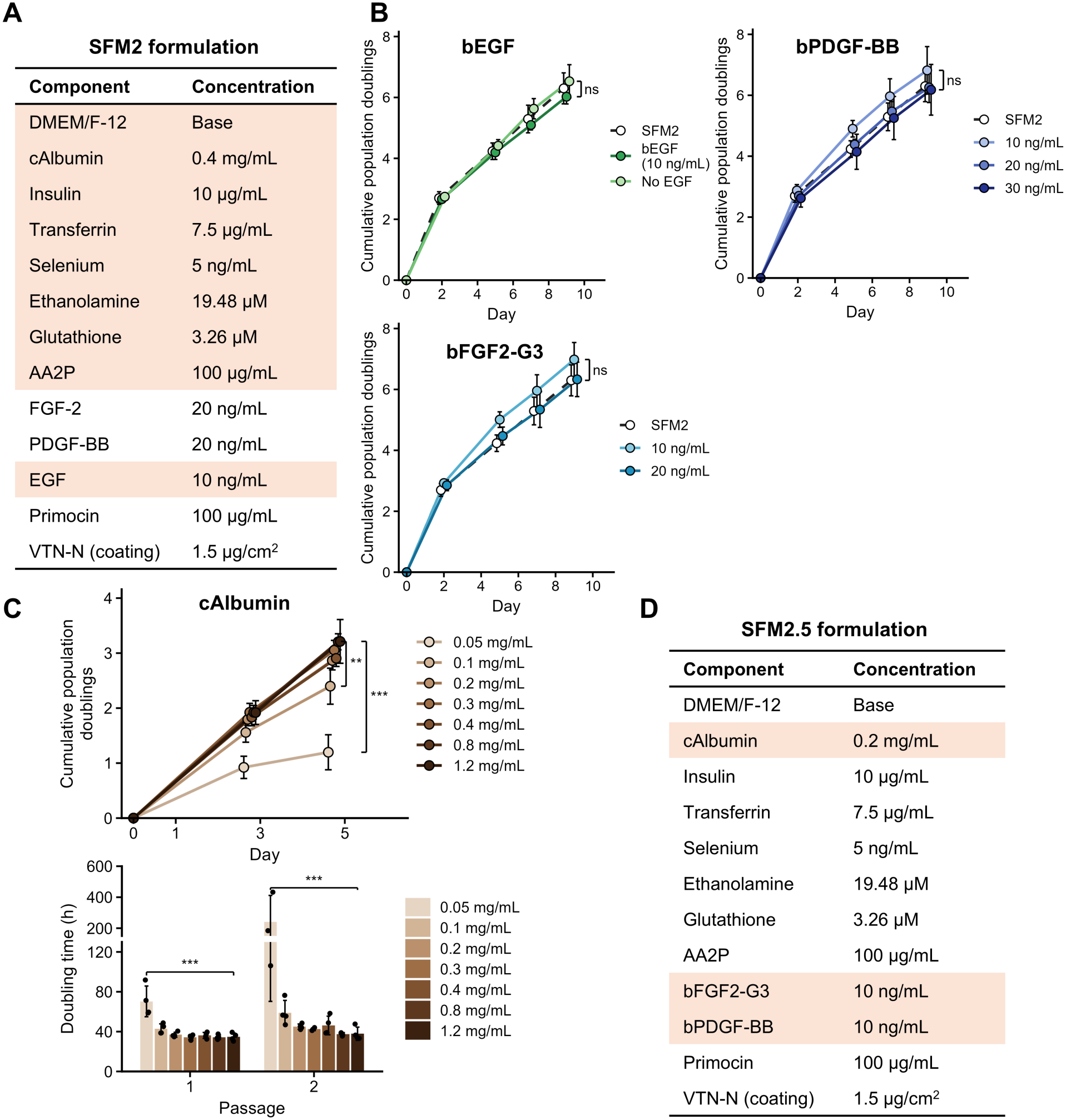
Multi-passage screening of growth factors and canola meal isolate (cAlbumin) concentrations for bovine dedifferentiated fat cell (bDFAT) expansion in serum-free medium (SFM). (A) SFM2 formulation. Shaded rows indicate modifications from SFM1.5. AA2P, ascorbic acid 2-phosphate; FGF-2, fibroblast growth factor 2; PDGF-BB, platelet-derived growth factor BB; EGF, epidermal growth factor; VTN-N, truncated vitronectin. (B) Multi-passage cumulative population doublings of bDFATs across various growth factor formulations (n = 4 for SFM2 and n = 3 for experimental groups). bEGF, bovine EGF; bFGF2-G3, thermostable form of bovine FGF-2; and bPDGF-BB, bovine PDGF-BB. (C) Cumulative population doublings and doubling time of bDFATs across cAlbumin concentrations (n = 4 per group, except n = 3 for 0.05 and 0.3 mg/mL). (D) SFM2.5 formulation. Shaded rows indicate modifications from SFM2, and EGF was omitted. Data are shown as mean ± SD. Statistical significance was determined by one-way ANOVA followed by Dunnett’s test at the final day against SFM2 in (B) and 1.2 mg/mL cAlbumin in (C). \*\**p* < 0.01, \*\*\**p* < 0.001; ns, not significant.

Using this SFM2 as the control, we conducted multi-passage screening (four passages over 9 days) to evaluate species orthologs (recombinant human vs bovine), thermal stability (FGF2-G3), and growth factor concentrations (Fig. 3B), as species-specific recombinant bovine growth factors and thermostable variants could improve bioactivity and stability at 37 °C (Dvorak et al., 2018). Replacing human EGF with bovine EGF (bEGF) or omitting EGF did not significantly alter cumulative population doublings compared with SFM2. Although our RNA-seq data showed expression of EGFR and ERBB2 with no endogenous EGF expression, suggesting that exogenous EGF might provide some benefit, EGF was not a key supplement for serum-free bDFAT expansion. Similarly, bovine FGF2-G3 (bFGF2-G3) and bovine PDGF-BB (bPDGF-BB) did not show significant differences in cumulative population doublings compared with SFM2 across the tested concentrations. Therefore, based on these results, we removed EGF while replacing human FGF-2 and PDGF-BB with 10 ng/mL each of bFGF2-G3 and bPDGF-BB, the lower tested concentration, which also showed the highest mean cumulative population doublings.

We then tested cAlbumin concentrations to determine the minimum concentration supporting serum-free growth (Fig. 3C). Higher cAlbumin concentrations generally appeared to support better growth. Compared with the highest tested concentration (1.2 mg/mL), 0.05 and 0.1 mg/mL cAlbumin resulted in lower cumulative population doublings, whereas 0.2 mg/mL and higher concentrations did not differ significantly. cAlbumin concentrations above 0.2 mg/mL also showed consistent mean doubling times of 34.4-46.2 h regardless of concentration; Therefore, we reduced cAlbumin to 0.2 mg/mL. Through these DoE, RNA-seq, and multi-passage screening experiments, we determined the essential medium components and formulated SFM2.5 for subsequent optimization (Fig. 3D).

### 3.4. Multi-objective Bayesian optimization for reduced-cost SFM development

Although establishing an SFM formulation that supports cell proliferation is an essential step in medium development, further optimization is required to ensure its economic feasibility for large-scale cultivated meat production. High production costs remain one of the major barriers to the commercialization of cultivated meat, with cell culture media, particularly growth factors and other recombinant proteins, representing a major cost driver (Quek et al., 2024; Mainali et al., 2025). Therefore, SFM development strategies should consider both biological performance and economic feasibility, a distinct requirement for cultivated meat, where achieving price parity is critical, unlike in pharmaceutical applications. In this context, we applied multi-objective Bayesian optimization incorporating component-level costs in the final stage of SFM development. This approach uses experimental data from an initial DoE to construct a GP surrogate model, which is iteratively updated with new experimental data obtained through acquisition function-guided selection (Fig. 4A). By directing experimental effort toward promising regions of the design space, Bayesian optimization can achieve efficient optimization with fewer experiments, potentially reducing experimental costs and hands-on time compared with conventional experimental design approaches (Cosenza et al., 2022; Narayanan et al., 2025).

**Fig. 4.**
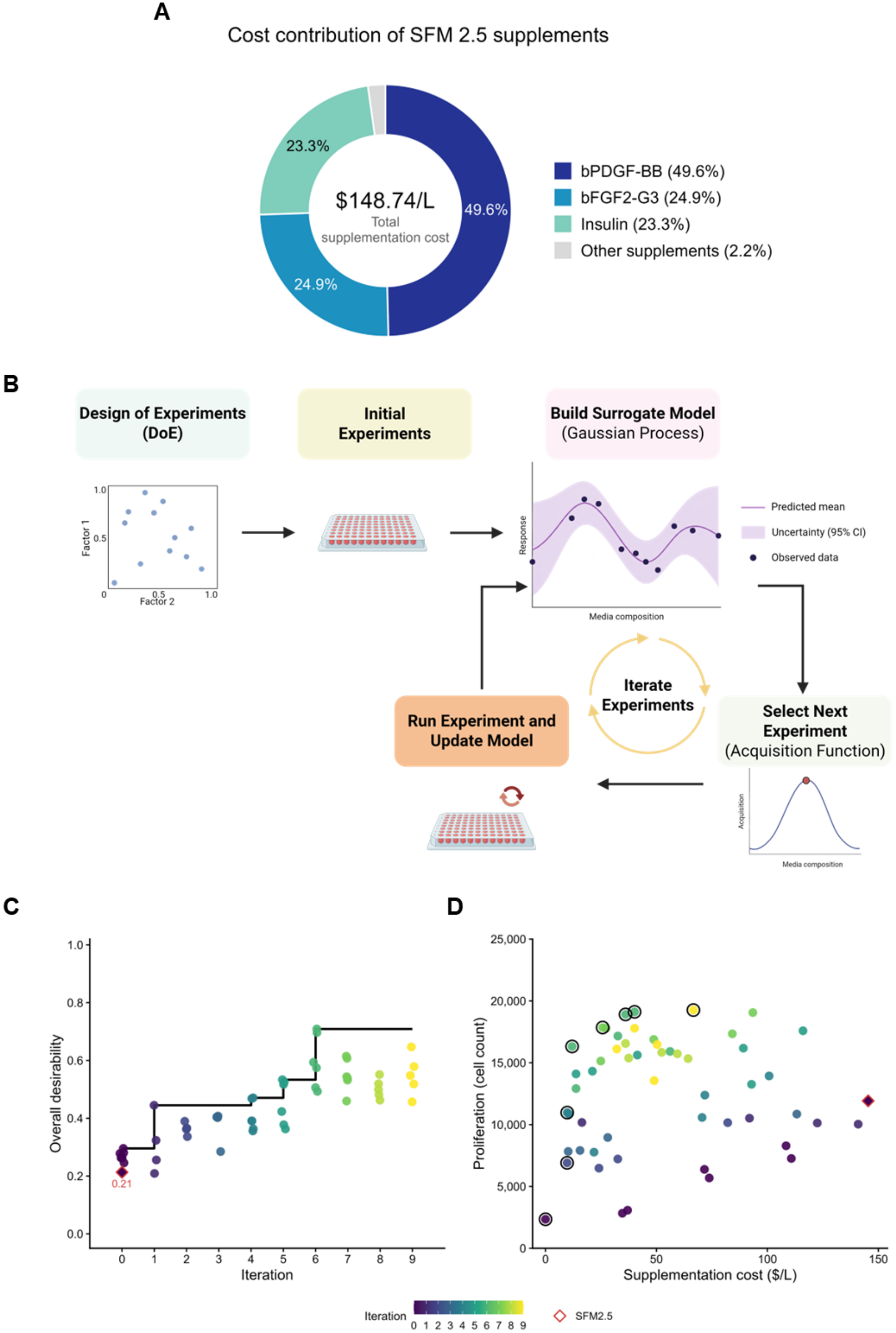
Bayesian optimization of serum-free medium formulations for cell proliferation and supplementation cost reduction. (A) Schematic overview of the Bayesian optimization workflow, including the initial design of experiments, construction of a Gaussian process surrogate model. (B) Cost contribution of individual supplements in SFM2.5. bPDGF-BB, bovine platelet-derived growth factor BB; bFGF2-G3, thermostable form of bovine fibroblast growth factor 2. (C) Progression of overall desirability over nine optimization iterations following the initial design of experiments (iteration 0). The black step line represents the cumulative maximum desirability. (D) Trade-off between cell proliferation and supplementation cost across all optimization iterations. Black-outlined circles indicate formulations on the observed Pareto front. In (C) and (D), red-outlined diamonds represent SFM2.5 evaluated at iteration 0, and point colors indicate the corresponding optimization iteration.

To identify target components for optimization, we examined cost breakdown of SFM2.5 supplements ($148.74/L). Three components (bPDGF-BB, bFGF2-G3, and insulin) accounted for 97.8% of the total supplementation cost (Fig. 4B and Table S2). Based on their contributions to the overall supplementation cost, these three components were selected as optimization variables, with their concentrations serving as input factors for the initial DoE.

As shown in Fig. 4C, the maximum overall desirability progressively increased throughout the optimization process. No further improvement in the maximum overall desirability was observed beyond iteration 6, suggesting that the optimization was approaching a plateau within the investigated formulation space. Although overall desirability increased as the optimization progressed, it was important to examine whether this improvement was partly attributable to inter-experimental variability rather than formulation-dependent effect alone. To assess potential changes in baseline cell proliferation, SFM2.5 was re-evaluated as a reference formulation during the later stages of optimization (iterations 7-9) (Table S3). The cell count obtained with SFM2.5 increased from 11,921 in the initial experimental design to 19,658, 16,133, and 19,240 in iterations 7, 8, and 9, respectively. These differences may reflect day-to-day and batch-to-batch variability, which has been reported in cell-based assays even under standardized experimental conditions (Niepel et al., 2019; Reddin et al., 2023), as well as progressive adaptation during continuous passaging, both of which are recognized challenges in algorithm-based media optimization (Zhou et al., 2023). Therefore, the improvement in overall desirability across iterations may reflect both formulation-dependent improvements and temporal changes in baseline cell proliferation.

Pareto front analysis was performed to visualize the trade-off between cell proliferation and supplementation cost (Fig. 4D). In multi-objective optimization, Pareto front represents a set of non-dominated solutions for which improvement in one objective cannot be achieved without compromising another (Zhou et al., 2023). As the optimization progressed, formulations evaluated in later iterations tended to approach the Pareto front, while exploration across a broad range of supplementation costs continued.

To assess the predictive performance of the GP surrogate model, leave-one-out cross-validation (LOOCV) was performed (Fig. S2). The model achieved a cross-validated R^2^ of 0.74 and RMSE of 2,305.2 cells, indicating reasonable predictive performance despite the potential inter-experimental variability discussed above.

### 3.5. Selection of optimized SFM formulations

Following the iterative Bayesian optimization process, two optimized SFM formulations (BO1 and BO2) were selected from the final GP surrogate model using different criteria. BO1 was selected with the objective of simultaneously maximizing predicted cell proliferation and minimizing supplementation cost (Fig. 5), while BO2 was selected to identify the formulation that maximizes predicted cell proliferation regardless of supplementation cost.

**Fig. 5.**
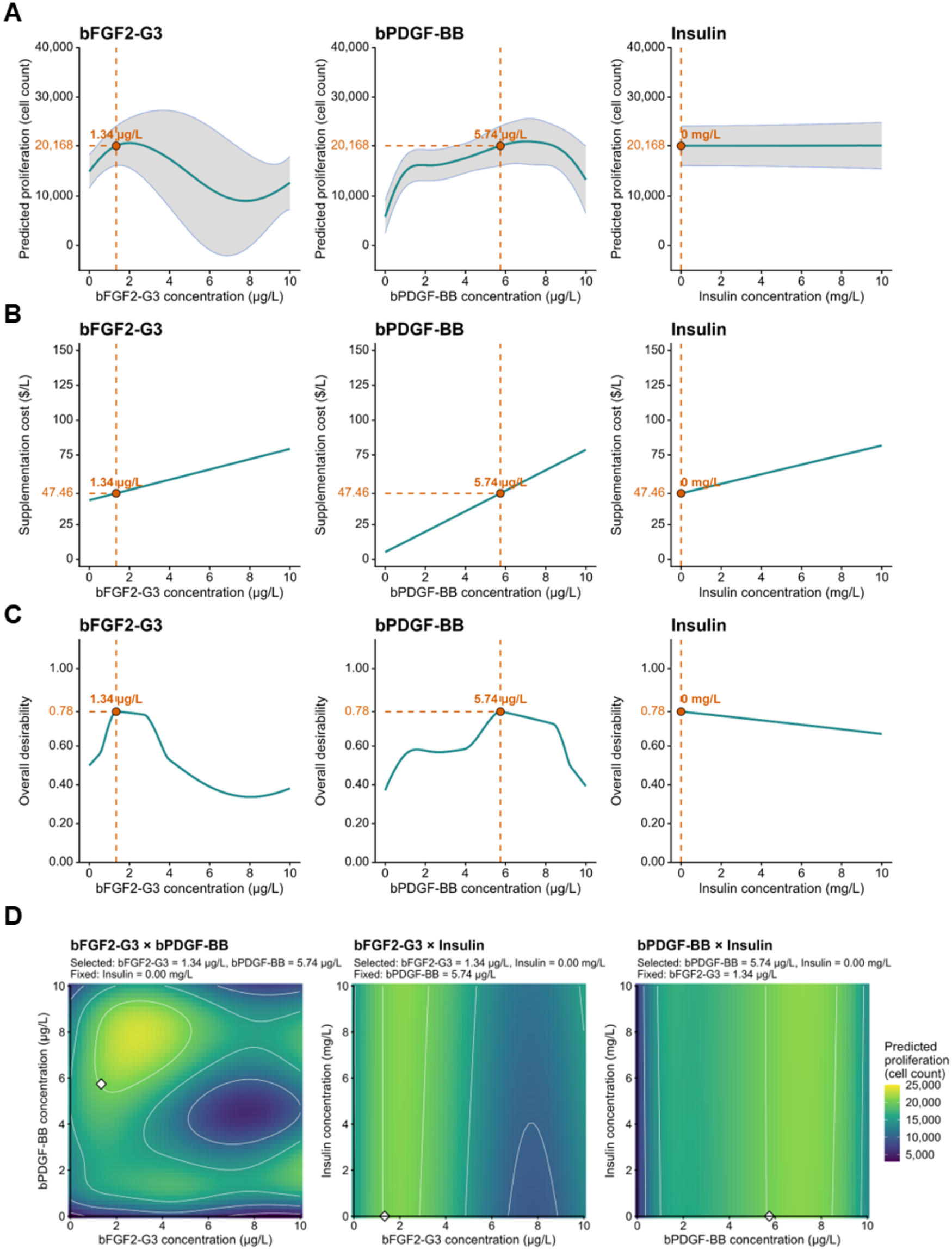
Prediction profiles of Bayesian-optimized formulation 1 (BO1) for maximizing cell proliferation and minimizing supplementation cost. (A) Gaussian process model-predicted cell proliferation, (B) supplementation cost, and (C) overall desirability as a function of thermostable form of bovine FGF-2 (bFGF2-G3), bovine PDGF-BB (bPDGF-BB), and insulin concentrations. In each profile, the concentration of one component was varied while the concentrations of the remaining components were held constant at their optimized values. The shaded regions in (A) represent the 95% confidence intervals of the predicted cell proliferation. Orange dashed lines and dots indicate the selected component concentrations and their corresponding response values. (D) Contour plots of predicted cell proliferation as a function of pairwise combinations of bFGF2-G3, bPDGF-BB, and insulin concentrations, with the remaining component held constant at its optimized concentration. White diamonds indicate the selected component concentrations, and the color scale represents predicted cell proliferation.

For BO1, the selected concentrations of bFGF2-G3, bPDGF-BB, and insulin were 1.34 μg/L, 5.74 μg/L, and 0 mg/L, respectively, resulting in a predicted cell count of 20,168 and a supplementation cost of $47.46/L, with an overall desirability of 0.78 (Fig. 5A-C). For BO2, the selected concentrations were 3.14 μg/L bFGF2-G3, 7.95 μg/L bPDGF-BB, and 10 mg/L insulin, yielding a predicted cell count of 24,344 and a supplementation cost of $104.88/L, with a desirability of 1 (Fig. 6A-C). Compared with SFM2.5, the supplementation costs of BO1 and BO2 were reduced by 67.4% and 27.9%, respectively (Table 1).

**Fig. 6.**
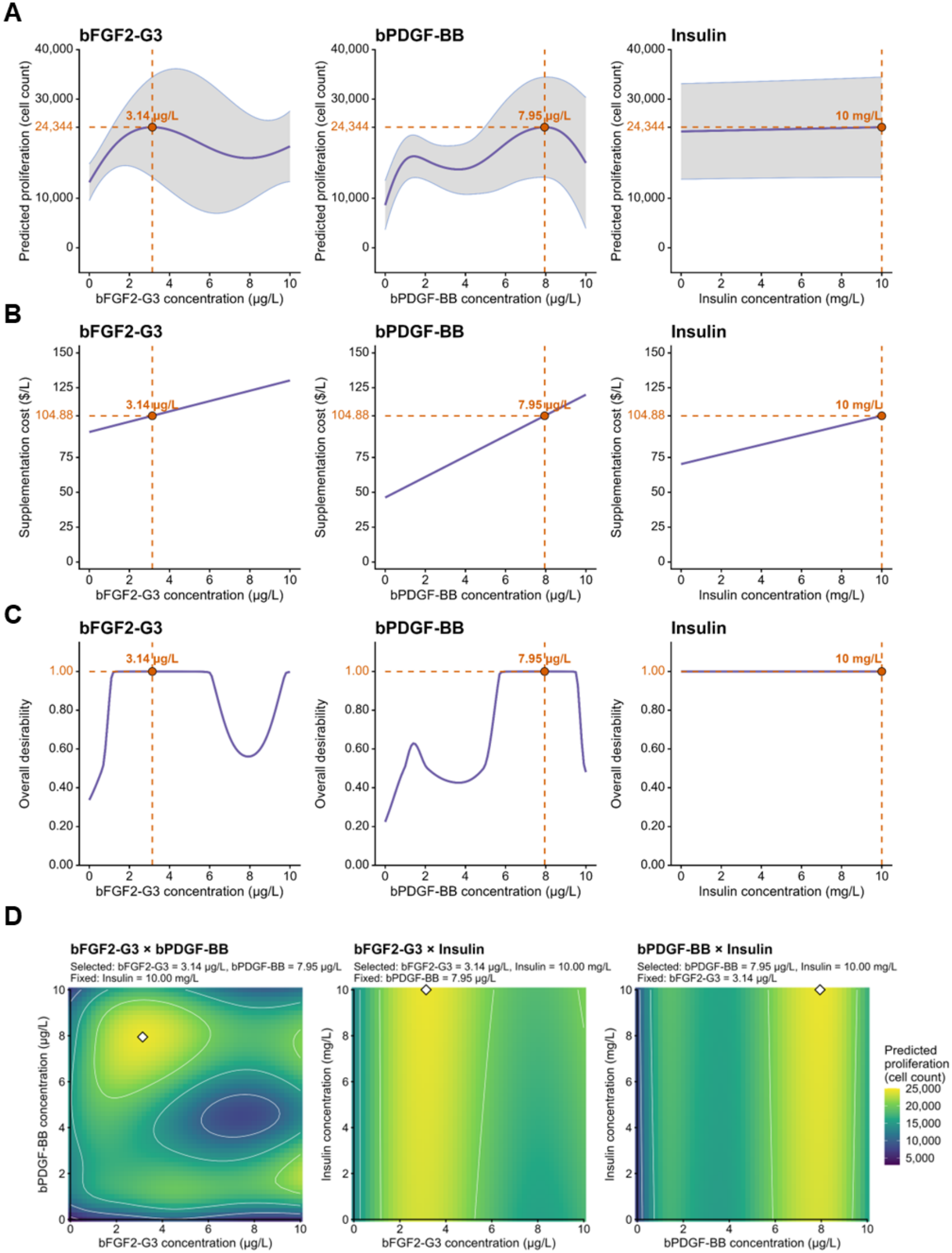
Prediction profiles of formulation 2 (BO2) selected as a reference from the Gaussian process (GP) to maximize cell proliferation without cost constraints. (A) GP model-predicted cell proliferation, (B) supplementation cost, and (C) overall desirability as a function of thermostable form of bovine FGF-2 (bFGF2-G3), bovine PDGF-BB (bPDGF-BB), and insulin concentrations. In each profile, the concentration of one component was varied while the concentrations of the remaining components were held constant at their optimized values. The shaded regions in (A) represent the 95% confidence intervals of the predicted cell proliferation. Orange dashed lines and dots indicate the selected component concentrations and their corresponding response values. Supplementation cost is presented for comparison but was not included in the optimization objective. (D) Contour plots of predicted cell proliferation as a function of pairwise combinations of bFGF2-G3, bPDGF-BB, and insulin concentrations, with the remaining component held constant at its optimized concentration. White diamonds indicate the selected component concentrations, and the color scale represents predicted cell proliferation.

**Table. 1.** Supplement concentrations and associated costs of SFM2.5 and serum-free medium formulations identified through Bayesian optimization.

|  | **SFM2.5** | **BO1** | **BO2** |
|---|---|---|---|
| **bFGF2-G3 (μg/L)** | 10.00 | 1.34 | 3.14 |
| **bPDGF-BB (μg/L)** | 10.00 | 5.74 | 7.95 |
| **Insulin (mg/L)** | 10.00 | 0 | 10.00 |
| **Supplementation cost (\$/L)** | 145.43 | 47.46 | 104.90 |
| **Cost reduction (%)** | - | 67.4 | 27.9 |

Cost reductions were calculated relative to the supplementation cost of SFM2.5. bFGF2-G3, thermostable form of bovine FGF-2; and bPDGF-BB, bovine PDGF-BB.

The prediction profiles demonstrated distinct concentration-dependent responses for bFGF2-G3, bPDGF-BB, and insulin under the two optimization strategies. For both BO1 and BO2, predicted cell proliferation exhibited nonlinear responses to bFGF2-G3 and bPDGF-BB concentrations, with the other two components held constant at their respective selected concentrations. The two-dimensional contour plots further confirmed that predicted proliferation was more sensitive to changes in bFGF2-G3 and bPDGF-BB concentrations than to changes in insulin concentration (Fig. 5D and 6D). Incorporating supplementation cost into the objective shifted BO1 toward lower bFGF2-G3 and bPDGF-BB concentrations than those yielding peak predicted proliferation. In contrast, the insulin response profiles were relatively flat across the concentration range for both BO1 and BO2, indicating that predicted cell proliferation was less sensitive to insulin concentration under the respective selected bFGF2-G3 and bPDGF-BB conditions. The predicted responses were consistent with our transcriptomic findings, which showed relatively low expression of INSR and IGF1R compared with FGFR1, PDGFRA, and PDGFRB (Fig. 2A), suggesting a greater dependence on FGF-2 and PDGF-BB signaling than on insulin signaling for cell proliferation.

Comparison of the two formulations revealed a trade-off between predicted cell proliferation and supplementation cost. BO1 exhibited a 17.2% lower predicted cell count than BO2 but achieved a 54.8 % lower supplementation cost. A trade-off between medium cost and cell growth was commonly observed in multi-objective Bayesian optimization of culture media (Cosenza et al., 2023).

### 3.6. Validation of optimized SFM formulations over multiple passages

To assess whether the optimized formulations supported sustained cell expansion, ibDFATs were cultured over five consecutive passages in BO1, BO2, and SFM2.5. During the first passage, BO1, BO2, and SFM2.5 achieved mean population doublings of 2.4, 3.2, and 3.1, respectively (Fig. 7A). The higher proliferation observed in BO2 compared with BO1 was consistent with the GP model predictions, which estimated cell counts of 20,168 and 24,344 for BO1 and BO2, respectively. Over subsequent passages, however, the difference in cumulative population doublings between BO1 and BO2 became increasingly pronounced. By day 18, BO1, BO2, and SFM2.5 reached 8.8, 13.4, and 13.1 cumulative doublings, respectively. BO1 exhibited significantly lower cumulative doublings than SFM2.5 (*p* < 0.001), whereas no significant difference was detected between BO2 and SFM2.5 (Fig. 7A). Mean doubling times remained relatively consistent throughout the culture period in BO2 and SFM2.5, ranging from 29 to 42 h for BO2 and from 30 to 39 h for SFM2.5. However, BO1 showed longer and more variable doubling times, ranging from 38 to 111 h, with a sharp increase at passage 4 (Fig. 7B).

**Fig. 7.**
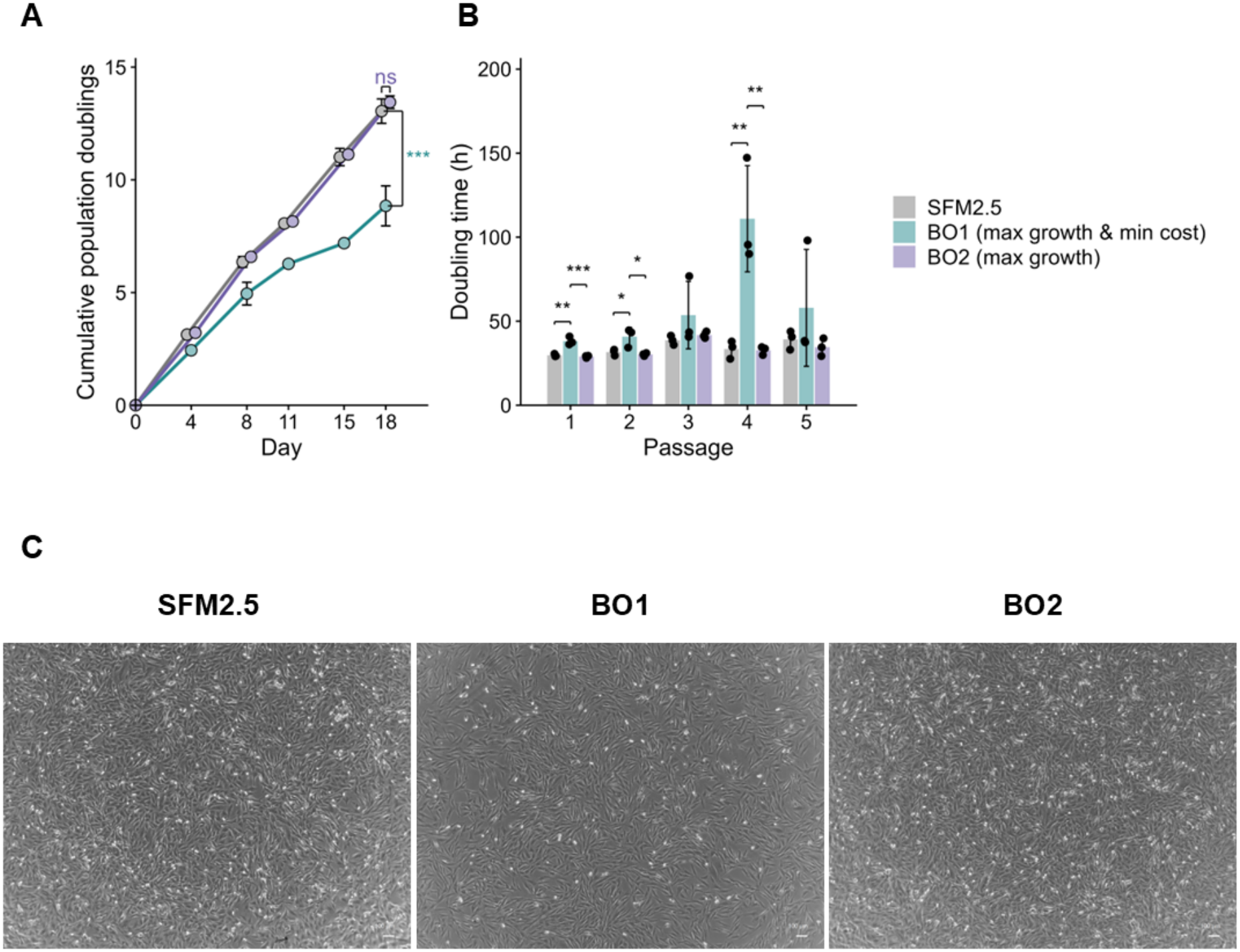
Proliferation and morphology of immortalized bovine dedifferentiated fat cells (ibDFATs) during multi-passage culture in Bayesian-optimized serum-free media. (A) Cumulative population doublings and (B) population doubling time of ibDFATs cultured in SFM2.5, BO1 (maximizing cell proliferation and minimizing supplementation cost), and BO2 (maximizing cell proliferation alone) over five consecutive passages (18 days). (C) Representative phase-contrast images of ibDFATs seeded at a density of 6,000 cells/cm^2^ and cultured in each medium for 4 days during the fourth passage. Scale bars, 100 μm. Data in (A) and (B) are presented as mean ± SD (n = 3). Statistical significance was determined using one-way ANOVA followed by Dunnett’s multiple comparisons test against SFM2.5 in (A) and Tukey’s multiple comparisons test in (B). Statistical comparisons in (A) are shown only for day 18. \**p* < 0.05, \*\**p* < 0.01, and \*\*\**p* < 0.001; ns, not significant.

Although BO2 was selected solely based on the objective of maximizing cell proliferation, it supported sustained cell expansion comparable to that achieved with SFM2.5 while reducing supplementation cost by 27.9%. In contrast, BO1 achieved a greater reduction in supplementation cost (67.4%) at the expense of proliferation performance. Nevertheless, BO1 supported continued cell proliferation throughout the 18-day culture period without insulin supplementation and showed similar morphology compared to BO2 and SFM2.5 (Fig. 7C), suggesting that exogenous insulin may not strictly required for ibDFAT proliferation under the conditions tested.

Although a moderate reduction in short-term proliferation may be acceptable when accompanied by substantial savings in supplementation cost, differences in growth rates can accumulate over successive passages, ultimately affecting the cost of producing a given amount of cell biomass. As the GP model was trained on cell counts obtained after four days of culture within a single passage, long-term proliferation performance was not directly considered during optimization. Incorporating long-term proliferation data from multiple consecutive passages into future optimization efforts may further improve the balance between supplementation cost and sustained cell expansion.

## 4. Conclusions

Despite increasing efforts to develop SFM for cultivated meat production, systematic strategies that address both cell-specific medium requirements and supplementation costs remain limited. In this study, we established a stepwise framework for developing reduced-cost SFM for bDFATs as a cell source in cultivated fat production. Given the complexity of cellular requirements and the impracticality of experimentally evaluating possible medium formulations, DoE and RNA-seq were used as complementary tools to screen and prioritize candidate components. Subsequent multi-passage experiments enabled the validation and progressive refinement of medium composition from SFM1 to SFM2.5. Once a baseline formulation was established, Bayesian optimization was applied to optimize supplement concentrations while accommodating multiple objectives, including cell proliferation and supplementation cost. This approach yielded two formulations, BO1 and BO2, which reduced supplementation costs by 67.4% and 27.9%, respectively, relative to SFM2.5, while supporting continued cell proliferation in BO1 and sustained cell expansion comparable to SFM2.5 in BO2. Overall, this study demonstrates the utility of integrating experimental screening, cell-specific biological information, and machine learning-based optimization into a systematic framework for reduced-cost SFM development, with potential applicability to the expansion of other cell types, such as muscle cells or fibroblasts, related to cultivated meat.

## Supporting information

Supplementary.docx

## Declaration of generative AI and AI-assisted technologies in the manuscript preparation process

During the preparation of this manuscript, the authors used Gemini (Google), ChatGPT (OpenAI), and Claude (Anthropic) to assist in the development, refinement, and debugging of R code for data analysis and visualization. All scripts were reviewed and validated by the authors.

## CRediT authorship contribution statement

**Bomi Park:** Conceptualization, Investigation, Methodology, Validation, Visualization, Writing-original draft. Writing-review & editing. **Taehwan Lim:** Conceptualization, Investigation, Data curation, Methodology, Visualization, Writing-original draft. Writing-review & editing. **Ruben Torres-Sanchez:** Investigation, Methodology. Writing-review & editing. **Yiling Zong:** Investigation. **Andrew J. Stout:** Supervision, Writing-review & editing. **Natalie R. Rubio:** Funding acquisition, Project administration. **John S. K. Yuen Jr:** Conceptualization, Investigation, Funding acquisition, Methodology, Project administration, Supervision, Writing-original draft, Writing-review & editing. **David L. Kaplan:** Conceptualization, Funding acquisition, Supervision, Writing-review & editing.

## Acknowledgements

This work was supported by the United States Department of Agriculture (USDA) under grant number 2021-05678.

## Appendix A. Supplementary data

Supplementary.docx

## Data availability

Data will be made available on request.

