## Supplementary.docx for "A framework for the development of serum-free media for bovine dedifferentiated fat cells in cultivated meat"

**Table S1.** Purchase prices and unit costs of supplements included in the cost calculation.

| Supplement | Purchase price (USD) | Package quantity | Unit cost |
| --- | --- | --- | --- |
| bFGF2-G3 | 185 | 50 μg | 3.70 USD/μg |
| bPDGF-BB | 369 | 50 μg | 7.38 USD/μg |
| Insulin | 69.25 | 20 mg | 3.46 USD/mg |

bFGF2-G3, thermostable form of bovine FGF-2; and bPDGF-BB, bovine PDGF-BB.

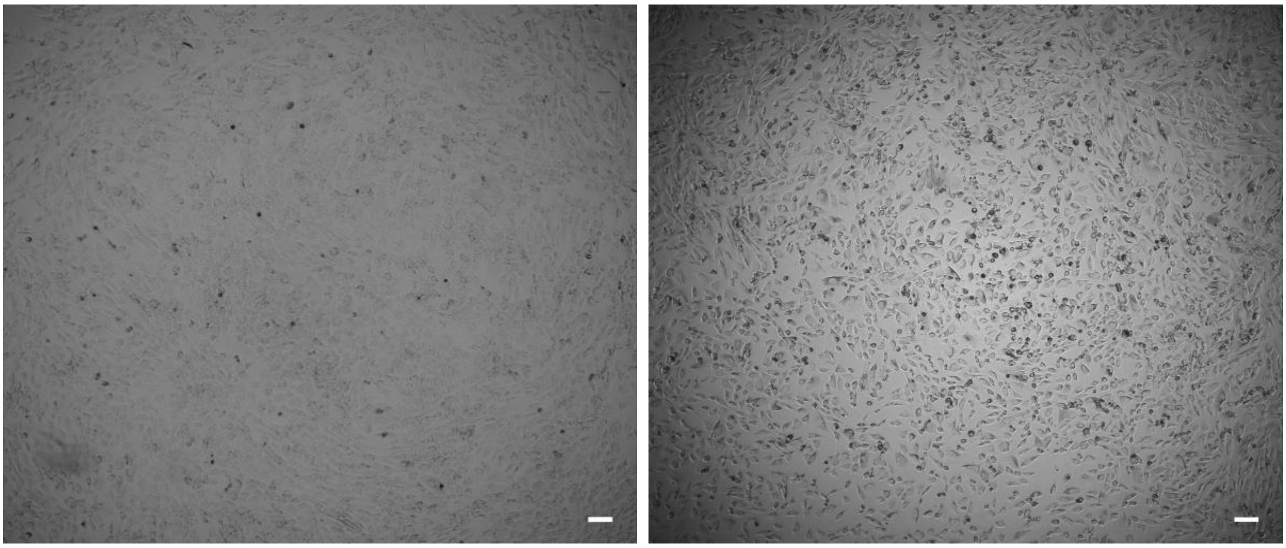

**Fig. S1. Morphological changes of bovine dedifferentiated fat cells cultured in SFM1.5 at P2 (left) and P4 (right).** Dark, opaque accumulations developed over passages. Scale bars, 100 μm.

**Table S2. Composition and supplementation cost breakdown of SFM2.5**

| Component | Manufacturer | Cat. No. | Concentration | | MW (g/mol) | Concentration (μg/L) | Package size (μg) | Density (g/mL) | Cost ($) | Cost ($/L) | Contribution (%) |
|---|---|---|---|---|---|---|---|---|---|---|---|
| DMEM/F-12 | Gibco | 11320033 | 99 | % | | | | | | | |
| Recombinant bovine/porcine FGF2-G3 (154 aa) | Qkine Ltd | Qk081-FG-0050 | 10 | ng/mL | | 10 | 50 | | 185.0 | 37.0 | 24.9 |
| Recombinant bovine PDGF-BB | Qkine Ltd | Qk079-FG-0050 | 10 | ng/mL | | 10 | 50 | | 369.0 | 73.8 | 49.6 |
| Recombinant human insulin (zinc solution) | Thermo Fisher Scientific | 12585014 | 10 | μg/mL | | 10,000 | 20,000 | | 69.3 | 34.6 | 23.3 |
| Recombinant human Transferrin | Fisher Scientific | NC9954311 | 8 | μg/mL | | 7,500 | 1,000,000 | | 363.5 | 2.7 | 1.8 |
| Sodium Selenite | Sigma-Aldrich | S5261 | 5 | μg/mL | | 5 | 100,000 | | 187.0 | 0.0 | 0.0 |
| Ethanolamine | Sigma-Aldrich | E0135 | 19 | μM | 61 | 1,190 | 506,000,000 | 1 | 86.0 | 0.0 | 0.0 |
| Reduced L-glutathione | Thermo Fisher Scientific | J62166-06 | 3 | μM | 307 | 1,001 | 5,000,000 | | 48.7 | 0.0 | 0.0 |
| Ascorbic Acid 2-Phosphate | Sigma-Aldrich | 49752 | 100 | μg/mL | | 100,000 | 100,000,000 | | 565.0 | 0.6 | 0.4 |
| Primocin | InvivoGen | ant-pm-05 | 1 | X | | | | | | | |
| cAlbumin | Deco Labs | CALB-L01-1G | 0.2 | mg/mL | | | | | | | |
| | | | | | | | | | ***Total ($/L)*** | ***148.74*** | |

MW, molecular weight. Molecular weight and density are provided only where required for cost calculations. The costs of DMEM/F-12, Primocin, and cAlbumin were excluded from the supplementation cost calculations. Cost contribution represents the percentage of the total supplementation cost attributable to each component.

**Table S3. Medium formulations and experimental outcomes from the initial factorial design and subsequent Bayesian optimization iterations.**

| Iteration | FGF-2 | PDGF-BB | Insulin | Proliferation (Cell count) | Cost ($/L) | Overall Desirability | Reason |
|---|---|---|---|---|---|---|---|
| 0 | 0 | 10 | 10 | 8289 | 108.4 | 0.26 | |
| 0 | 10 | 0 | 10 | 6382 | 71.6 | 0.30 | |
| 0 | 10 | 0 | 0 | 3079 | 37.0 | 0.27 | |
| 0 | 10 | 10 | 10 | 11921 | 145.4 | 0.21 | |
| 0 | 0 | 10 | 0 | 5688 | 73.8 | 0.28 | |
| 0 | 10 | 10 | 0 | 7264 | 110.8 | 0.25 | |
| 0 | 0 | 0 | 0 | 2348 | 0.0 | 0.28 | |
| 0 | 0 | 0 | 10 | 2836 | 34.6 | 0.26 | |
| 1 | 9.68 | 4.14 | 7.39 | 10520 | 91.9 | 0.32 | Max Expected Improvement |
| 1 | 8.82 | 10.00 | 9.97 | 10037 | 140.9 | 0.21 | Max Desirability Std Dev |
| 1 | 0.08 | 0.42 | 3.76 | 10177 | 16.4 | 0.44 | Max Desirability Std Dev |
| 1 | 9.56 | 9.85 | 4.17 | 10133 | 122.5 | 0.26 | Max Multimodel Std Dev |
| 1 | 10.00 | 10.00 | 10.00 | 7585 | 145.4 | 0.18 | SFM2.5 (reference) |
| 2 | 1.25 | 0.02 | 5.56 | 6481 | 24.1 | 0.36 | Max Expected Improvement |
| 2 | 0.37 | 9.67 | 2.71 | 10159 | 82.1 | 0.34 | Max Multimodel Std Dev |
| 2 | 0.42 | 0.08 | 8.78 | 7222 | 32.6 | 0.37 | Max Desirability Std Dev |
| 2 | 1.04 | 0.11 | 1.46 | 6910 | 9.7 | 0.39 | Max Desirability Std Dev |
| 3 | 9.70 | 9.70 | 1.67 | 10854 | 113.3 | 0.28 | Max Multimodel Std Dev |
| 3 | 0.04 | 0.63 | 3.11 | 7911 | 15.5 | 0.40 | Max Expected Improvement |
| 3 | 0.71 | 0.40 | 6.48 | 8960 | 28.0 | 0.40 | Max Desirability Std Dev |
| 3 | 1.59 | 0.32 | 0.58 | 7831 | 10.2 | 0.41 | Max Desirability Std Dev |
| 4 | 0.48 | 0.79 | 0.62 | 10971 | 9.8 | 0.47 | Max Expected Improvement |
| 4 | 0.40 | 8.86 | 9.79 | 13937 | 100.8 | 0.36 | Max Multimodel Std Dev |
| 4 | 5.40 | 0.10 | 0.33 | 7774 | 21.9 | 0.39 | Max Desirability Std Dev |
| 4 | 0.21 | 9.52 | 0.22 | 12385 | 71.8 | 0.39 | Max Multimodel Std Dev |
| 4 | 9.74 | 0.29 | 9.36 | 10579 | 70.6 | 0.36 | Max Multimodel Std Dev |
| 4 | 0.29 | 0.37 | 1.88 | 10883 | 10.3 | 0.47 | Max Desirability Std Dev |
| 5 | 0.15 | 2.70 | 0.18 | 14319 | 21.1 | 0.53 | Max Desirability Std Dev |

| | | | | | | | |
|---|---|---|---|---|---|---|---|
| 5 | 0.10 | 5.40 | 0.35 | 15625 | 41.4 | 0.52 | Max Desirability Std Dev |
| 5 | 9.94 | 6.19 | 9.71 | 17589 | 116.0 | 0.38 | Max Multimodel Std Dev |
| 5 | 0.32 | 1.59 | 0.25 | 14099 | 13.7 | 0.53 | Max Expected Improvement |
| 5 | 9.59 | 7.01 | 0.55 | 16182 | 89.2 | 0.42 | Max Multimodel Std Dev |
| 5 | 0.09 | 7.91 | 9.87 | 13259 | 92.9 | 0.36 | Max Multimodel Std Dev |
| 6 | 0.45 | 3.65 | 7.95 | 15919 | 56.1 | 0.49 | Max Desirability Std Dev |
| 6 | 0.70 | 3.52 | 1.17 | 17164 | 32.6 | 0.57 | Max Desirability Std Dev |
| 6 | 1.38 | 3.97 | 0.48 | 18910 | 36.0 | 0.70 | Max Desirability Std Dev |
| 6 | 0.95 | 0.95 | 0.42 | 16320 | 12.0 | 0.59 | Max Desirability Std Dev |
| 6 | 0.32 | 1.59 | 0.25 | 12917 | 13.7 | 0.51 | Replicate Best Training Run |
| 6 | 1.85 | 4.44 | 0.15 | 19116 | 40.1 | 0.71 | Max Desirability Std Dev |
| 7 | 0.38 | 6.56 | 9.94 | 17344 | 84.2 | 0.39 | Max Multimodel Std Dev |
| 7 | 4.35 | 0.68 | 1.78 | 17788 | 27.3 | 0.46 | Max Desirability Std Dev |
| 7 | 9.97 | 3.18 | 9.57 | 19059 | 93.5 | 0.61 | Max Multimodel Std Dev |
| 7 | 1.50 | 2.50 | 0.50 | 17854 | 25.7 | 0.54 | Max Multimodel Std Dev |
| 7 | 2.22 | 2.22 | 0.08 | 15142 | 24.9 | 0.61 | Max Expected Improvement |
| 7 | 8.89 | 2.09 | 0.14 | 16886 | 48.8 | 0.54 | Max Desirability Std Dev |
| 7 | 10.00 | 10.00 | 10.00 | 19658 | 145.4 | 0.53 | SFM2.5 (reference) |
| 8 | 1.38 | 3.97 | 0.48 | 16557 | 36.0 | 0.37 | Replicate Best Training Run |
| 8 | 4.03 | 2.26 | 1.71 | 15379 | 37.5 | 0.55 | Max Desirability Std Dev |
| 8 | 0.76 | 2.09 | 9.85 | 15840 | 52.4 | 0.52 | Max Desirability Std Dev |
| 8 | 0.20 | 5.77 | 4.66 | 15725 | 59.4 | 0.50 | Max Desirability Std Dev |
| 8 | 0.35 | 4.10 | 9.46 | 15337 | 64.3 | 0.48 | Max Desirability Std Dev |
| 8 | 10.00 | 10.00 | 10.00 | 16133 | 145.4 | 0.46 | SFM2.5 (reference) |
| 9 | 0.98 | 8.41 | 0.27 | 19262 | 66.6 | 0.65 | Max Desirability Std Dev |
| 9 | 1.85 | 4.44 | 0.15 | 17792 | 40.1 | 0.26 | Replicate Best Training Run |
| 9 | 2.00 | 3.33 | 0.04 | 16116 | 32.1 | 0.58 | Max Desirability Std Dev |
| 9 | 0.30 | 2.88 | 7.67 | 13561 | 49.0 | 0.55 | Max Desirability Std Dev |
| 9 | 0.41 | 6.35 | 0.57 | 16477 | 50.3 | 0.46 | Max Desirability Std Dev |
| 9 | 10.00 | 10.00 | 10.00 | 19240 | 145.4 | 0.519 | SFM2.5 (reference) |

Entries labeled “SFM2.5 (reference)” were evaluated solely as a reference formulation and excluded from the Bayesian optimization process.

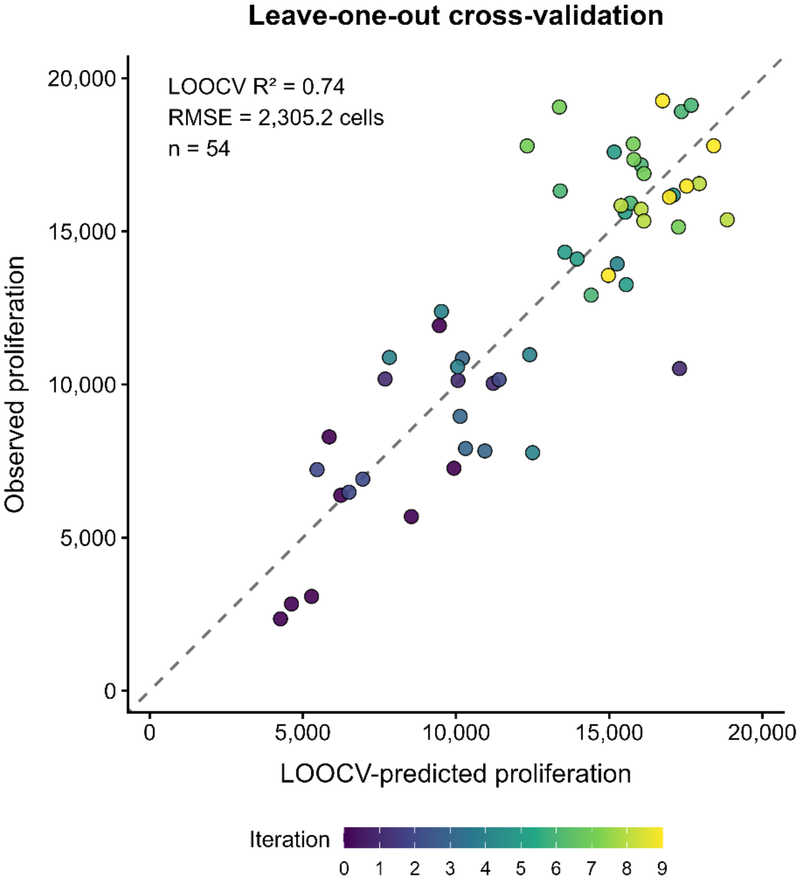


**Fig S2. Leave-one-out cross-validation (LOOCV) of the Gaussian process (GP) surrogate model.**
Observed cell proliferation is plotted against LOOCV-predicted values across 54 experimental records. Each point represents an individual experimental record, and the dashed diagonal line indicates perfect agreement between predicted and observed values. Model predictive performance was evaluated using the coefficient of determination ($R^2$) and root mean square error (RMSE).
